# LRRTM4 restricts laminar-specific interstitial axon branching in neocortical excitatory projection neurons

**DOI:** 10.64898/2026.12.04.769248

**Authors:** Jakub Ziak, Brian Trigg, Yijun Xu, Nyle Dar, Wei-Ming Kao, Xinyu O. Jin, Sriram Sudarsanam, Luis Guzman-Clavel, Soraia Barao, Ulrich Mueller, Alex L. Kolodkin

## Abstract

In the cerebral cortex, cortical projection neuron (CPN) interstitial axon branching is stereotyped and laminar-specific. Mammalian excitatory CPNs elaborate interstitial axon branches extending from the axon shaft that serve to connect CPNs with intraareal and interareal targets. Factors that regulate interstitial axon branching off of the axon shaft *in vivo* remain to be characterized. From a pool of neocortical somatosensory layer 2/3 CPN axonal cell surface proteins, we find that the adhesion molecule LRRTM4 serves as an interstitial axon branch-restricting factor for layer 2/3 CPNs: inhibiting CPN interstitial axon branching in layer 4. Laminar-specific restriction of layer 2/3 CPN interstitial axon branching in layer 4 is mediated *in trans* by the transmembrane protein Unc5D and membrane-associated glypicans 5 and 6. These results dissect for the first time a network of membrane proteins that regulate laminar-specific interstitial axon branching in mammalian CPNs.

## Main Text

The complexity of neuronal morphology in mammalian excitatory cortical projection neurons (CPNs) is in part manifested by the elaboration of interstitial axon branches off of the axon shaft that serve to connect individual CPNs with multiple target (1–6). In the cerebral neocortex, CPN interstitial axon branching is stereotyped and laminar-specific, and it is required for generating functional cortical circuitry (1,7). For example, in the mouse barrel cortex, layer 4 excitatory spiny neurons are the major targets of thalamocortical afferents from the ventral posteromedial (VPM) nucleus (8). Layer 4 CPNs are highly interconnected and also densely innervate layer 2/3 CPNs, while layer 2/3 CPNs avoid layer 4 and excite nearby layer 2/3 CPNs or layer 5 pyramidal neurons (9). Accordingly, layer 2/3 CPN interstitial axon branches extend mainly in layers 2/3 and 5, but not in layer 4 (10–13). Violating this rule through the formation of excessive interstitial axon branches in layer 4, or an insufficient number of these branches in layer 5, could lead to the disruption of cortical excitatory signaling, such as aberrant feedback facilitation of layer 4 neurons by layer 2/3 CPNs.

The unique interstitial axon branching patterns exhibited by different classes of CPNs are essential for generating precise intracortical neuronal connections, and multiple anatomical studies in mammals describe CPN class-specific distinct interstitial axon branching patterns (reviewed in (1)). To date a wide range of guidance cues, their receptors, and intracellular signaling pathways have been shown to mediate attractive and repulsive axon guidance (14). In contrast, it remains to be determined how laminar-specific interstitial axon branching is established and which ligands and receptors promote or inhibit laminar-specific CPN interstitial axon branching.

Though previous studies have identified a very few molecular regulators of axon branching *in vitro* (reviewed in (2,15)), translation of these findings to an *in vivo* context is challenging. We have established approaches for robust and sparse CPN labeling *in vivo* that are compatible with cell-autonomous genetic perturbations and the ability to quantitatively assess axon branch morphologies (16,17). Using these approaches, we identify novel signaling involving a transmembrane protein expressed on layer 2/3 CPNs and one expressed in a specific cortical layer that serves to inhibit interstitial axon branching, providing a link between extrinsic and intrinsic factors that regulate laminar specific CPN axon targeting.

### LRRTM4 is a novel regulator of 2/3 CPN interstitial axon branching

Layer 2/3 CPNs and layer 4 CPNs in the murine somatosensory cortex exhibit mutually exclusive interstitial axon branching patterns (Fig. 1A). The underlying cellular and molecular mechanisms that mediate these patterns are poorly understood, and in particular the identity of membrane-associated proteins that regulate laminar-specific interstitial axon branching are unknown. We hypothesized that expression of membrane-associated molecules that promote or inhibit laminar-specific interstitial axon branching would show complementary expression patterns between layer 2/3 and layer 4 CPNs. Therefore, we used single cell transcriptomic profiling (scRNA seq) to analyze RNA expression in these two cell types in the developing postnatal day 13 (P13) murine neocortex (Fig. S1A, B; Table S1). We identified more than 300 genes encoding membrane-associated proteins differentially expressed between layer 2/3 and layer 4 CPNs. 161 of these genes were present in at least 40% of sequenced layer 2/3 CPNs. Of these, 10 genes (*Pcdh8*, *Ntrk3*, *Lrrtm3*, *Lrrtm4*, *Met*, *Ramp3*, *Pcdh17*, *Igf1r*, *Tmem108*, *Neto2*) showed at least a 2-fold increase in the expression ratio of layer 2/3 compared to layer 4 CPNs (Fig. 1B). We next performed a CRISPR-based loss-of-function (LOF) *in vivo* survey of these genes, knocking them out as previously described (17) at embryonic day 15.5 (E15.5) or at P1 and scoring interstitial axonal branching phenotypes at P14. For this survey we utilized a tamoxifen-dependent bipartite recombinase system we have developed that allows for sparse (∼1–100 neurons/brain) and robust neuronal labeling, with the capacity to perform temporally controlled genetic manipulations (Fig. S1C, see also Methods for details and (16,17)). We performed *in utero* electroporation (IUE) on E15.5 embryos with a mixture of plasmids encoding two recombinases (tamoxifen-dependent Cre encoded by a *pCAG-Cre-ERT_2_* plasmid, and Cre-dependent FlpO encoded by a *pEF1-Flex-FlpO* plasmid), a fluorophore (FlpO-dependent mCherry, expressed from *pCAG-Frt-STOP-Frt [FSF]-mCherry*), and gRNAs with Cas9 and GFP (*pX458* polycistronic plasmid encoding two gRNAs, Cas9, and GFP). This permits quantitative assessments at single cell resolution of individual CPN axon morphologies. Cas9 was expressed either at E15.5 (*pX458* plasmid, constitutive expression) or starting at P1 using tamoxifen-dependent expression (modified *pX458-FSF* plasmid containing an *-FSF-* cassette at the 5’ site of Cas9 coding sequence). We observed that *Lrrtm4*, which encodes leucin-rich repeat trans<u>m</u>embrane protein 4, is necessary for correct laminar-specific interstitial axon branching (Figure S1D, E). Specifically, *Lrrtm4*-deficient layer 2/3 CPNs form ectopic interstitial axon branches in cortical layer 4, a branching pattern rarely observed in these CPNs. *Lrrtm4^-/-^* global null mice display a similar phenotype (Fig. 1C, D). LRRTM4 is, therefore, necessary for inhibiting interstitial axon branching of layer 2/3 CPNs in layer 4. Next, we asked if loss of *Lrrtm4* affects interlaminar connectivity utilizing wheat germ agglutinin (WGA) transsynaptic labeling (18). We expressed an anterograde WGA-mCherry transsynaptic tracer in layer 2/3 CPNs at E15.5 and then quantified the number of mCherry-positive neurons in layers 4 and 5 at P21. In line with the axon branching phenotype we observe in the absence of LRRTM4, the ratio of mCherry-labelled neurons between layer 4 and layer 5 is increased in *Lrrtm4^-/-^* null mice (Fig. 1E). This suggests that these ectopic interstitial axon branches in layer 4, like normally elaborated branches in other cortical layers, can form connections with other cells in this layer.

**Fig. 1.**
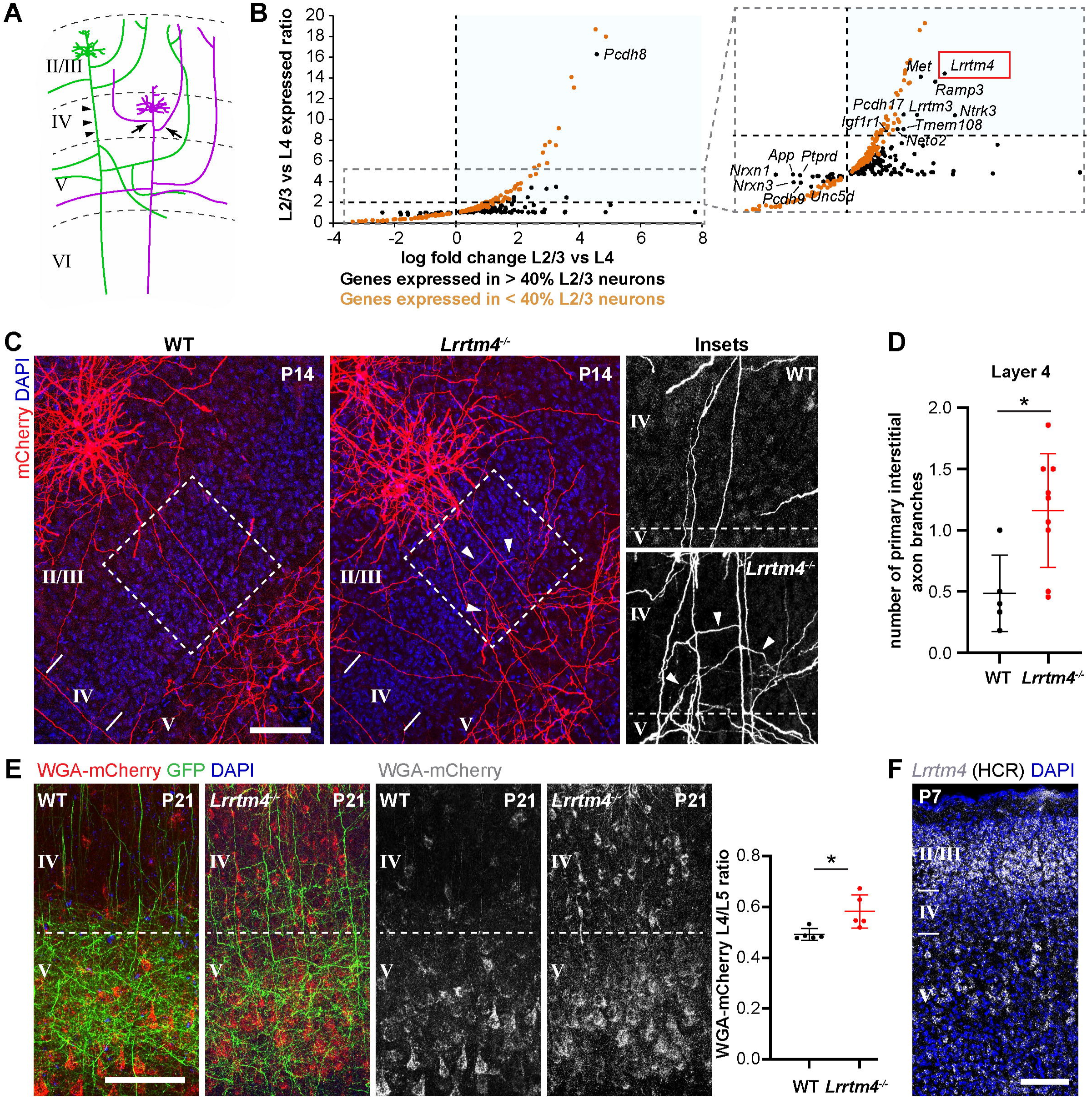
Loss of LRRTM4 in layer 2/3 CPNs causes ectopic interstitial axon branching in the layer 4. (A) Mutually exclusive interstitial axon branching pattern of layer 2/3 CPNs (green) and layer 4 CPNs (magenta) in the layer 4 (arrowheads - no branches, arrows - branches present). (B) Differentially expressed genes encoding membrane proteins in layer 2/3 and 4 CPNs. (C) Layer 2/3 CPNs in *Lrrtm4^-/-^* mice show increased interstitial axon branching in the layer 4. Confocal images of representative neurons are shown, with insets from axonal segments passing through layer 4 (arrowheads, ectopic interstitial branches). Scale bar: 100 µm. (D) Data quantification from the experiment shown in the panel (C). Primary interstitial axon branches were quantified in the layer 4. Data are presented as dot plots where each dot represents averaged number of interstitial axon branches per single electroporated animal (∼10 neurons were scored per animal, see Table S4 for details). For the description of statistics, see Materials/Methods. Data were fitted into the Mixed Effects Model (17,60) and analyzed with a t-test or a one-way ANOVA. Table S4 contains absolute p values for all comparisons. Animal numbers are as follows: WT n=5, *Lrrtm4^-/-^* n=9, * p<0.05. (E) Anterograde transsynaptic tracing of layer 2/3 CPNs. WGA-mCherry genetic tracer together with GFP were expressed in layer 2/3 CPNs by *in utero* electroporation at E15.5. WGA-mCherry^+^ cells were quantified in the layer 4 and layer 5, and layer 4/5 ratio is plotted for every animal. Scale bar: 100 µm. n=5 for both conditions. * p<0.05. (F) *In situ* hybridization chain reaction (HCR) reveals *Lrrtm4* transcripts enrichment in the layer 2/3 at P7 cortex. Scale bar: 100 µm.

These results are surprising since LRRTM4 is best known as a postsynaptic cell adhesion molecule that serves roles in excitatory synapse development (19–21). Yet, *Lrrtm4* transcripts are detectable in the layer 2/3 CPNs in the first postnatal week in mice (Fig. 1F, Fig. S1F), well before the establishment of robust functional synaptic connectivity. *Lrrtm4^-/-^* mice show reduced numbers of dendritic spines and also decreased mEPSCs in hippocampal granule cells (20). Therefore, we next asked if LRRTM4 restricts interstitial axon branching through regulation of neuronal excitability despite the fact that previous work, including our own observations (10,22,23), do not support a neural activity-dependent role for regulation of early postnatal elaboration of CPN interstitial axon branches. To determine if manipulating neuronal activity in *Lrrtm4^-/-^* mutants influences interstitial axon branching, we expressed Kir2.1 or excitatory DREADDs in *Lrrtm4^-/-^* layer 2/3 CPNs via IUE at E15.5 and analyzed these mice at P8 - P14 for the presence of ectopic interstitial axon branches. Lowering or elevating neural activity in layer 2/3 CPNs did not have an effect on interstitial axon branching phenotypes in *Lrrtm4^-/-^* global null mutants or wild type mice (Fig. S2A, B), suggesting that in this context LRRTM4 regulates CPN axon branching independent of neural activity.

We next asked whether the time-course of ectopic layer 4 axon interstitial branch formation by LRRTM4-deficient layer 2/3 CPNs coincides with our previous determination (10) of normal layer 2/3 interstitial axon branching during postnatal development. Ectopic layer 2/3 CPN interstitial axon branches in layer 4 were detectable at P5 in *Lrrtm4^-/-^* null mutants and their numbers increased by P7 (Fig. 2A, B), a developmental interval that precedes synaptogenesis in these neurons (24) but is in line with when layer 2/3 CPN interstitial axon branches normally develop in layer 2/3 and in layer 5. To refine our assessment of ectopic layer 2/3 CPN interstitial axon branching in the absence of LRRTM4, we electroporated conditional *CreERT_2_* and *FlpO*-dependent LOF microRNA-based constructs (25), and injected tamoxifen on different postnatal days (P4&5 or P7&8) to induce loss of *Lrrtm4* in distinct temporal windows (Fig. 2C). Ectopic interstitial axon branches were detected in P14 mice that were injected with tamoxifen at P4 and at P5, but not at P7 and P8 (Fig. 2D, E). Time-course analysis of cell-autonomous *Lrrtm4* knockdown in layer 2/3 CPNs at P1 and P2 also revealed ectopic axon branches when analyzed at P4 and at P7 (Fig. S2C). LRRTM4 therefore restricts interstitial axon branching during a time window between P0 - P6, when interstitial axon branches are normally established by layer 2/3 CPNs *in vivo* (10). Taken together, these experiments reveal a novel role for LRRTM4 in constraining developing CPN neuronal connectivity, and they provide identification of the first transmembrane protein capable of regulating excitatory CPN interstitial axon branching *in vivo*.

**Fig. 2.**
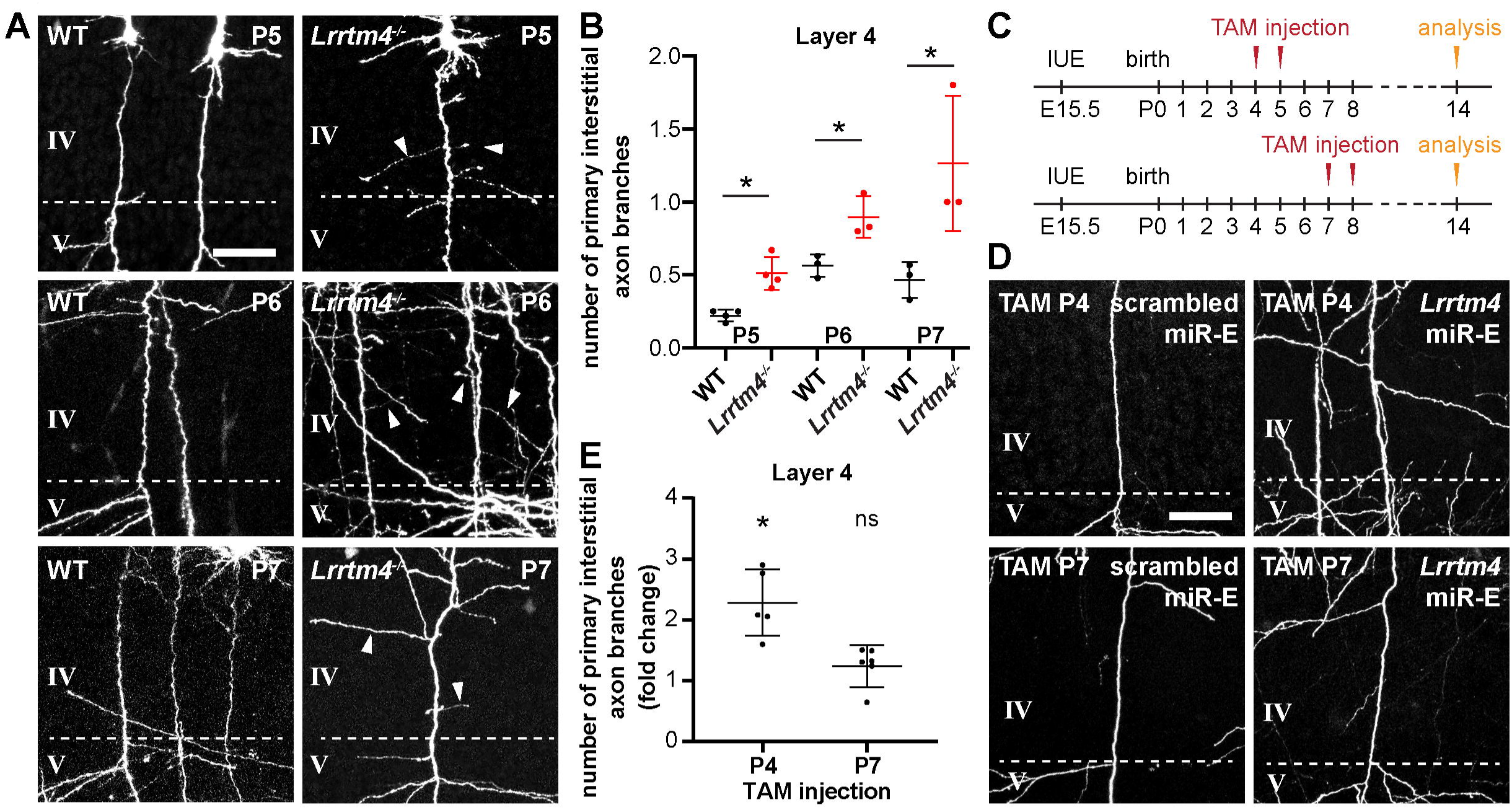
Layer 2/3 CPN ectopic interstitial axon branches form within the first postnatal week in *Lrrtm4* deficient neurons. (A) Temporal development of interstitial axon branching (arrowheads) in *Lrrtm4^-/-^* mice. Scale bar: 50 µm. (B) Data quantification from the experiment shown in the panel (A). P5 WT n=4, *Lrrtm4^-/-^* n=4, all other conditions n=3. * p<0.05. **(C)** Schematic of the experiment. E15.5 embryos were electroporated with tamoxifen-dependent miR-E construct to abrogate *Lrrtm4* expression at indicated days and analyzed at P14. **(D)** LRRTM4 loss-of-function in layer 2/3 CPNs induced at P4, but not at P7, causes formation of ectopic interstitial axon branches within layer 4. Scale bar: 50 µm. **(E)** Data quantification from the experiment shown in the panel (D). Data are presented as a fold change between *Lrrtm4* miR-E and scrambled miR-E. n=5 for both conditions * p<0.05.

### The short isoform of LRRTM4 inhibits interstitial axon branching through GSK3β

*Lrrtm4* alternative mRNA splicing produces two LRRTM4 isoforms: short (LRRTM4-S) and long (LRRTM4-L, Fig. S3A) (26). The sole difference between them is their intracellular (IC) domains; LRRTM4-S has at its C-terminus a PDZ-binding motif (-ECEV), while LRRTM4-L does not and instead possesses a C-terminal cytoplasmic domain 72 amino acids longer than the LRRTM-S IC domain. The terminal LRRTM4-S -ECEV motif recognizes PDZ domains, the protein-protein interaction modules of PDZ domain-containing proteins. Exon 2 of the *Lrrtm4* gene encodes most of the LRRTM4-S amino acid sequence, and the alternative carboxy-terminus of LRRTM4-L is encoded by exon 3.

To assess expression of LRRTM4 isoforms in layer 2/3 CPNs *in vivo*, we performed an endogenous knock-in of an Alpha tag tandem into exon 2 or exon 3 of *Lrrtm4* (Fig. S3B, C) (17,27,28). For both LRRTM4 isoforms, the Alpha-tag signal was present in the somatodendritic compartment, as expected. Importantly, we also detected Alpha-tag in layer 2/3 CPN axons, indicating that subcellular distribution is not restricted to dendrites for both LRRTM4 isoforms. To determine whether there are functional differences between the two LRRTM4 isoforms, we expressed LRRTM4-S or LRRTM4-L in *Lrrtm4^-/-^* null mutant layer 2/3 CPNs and asked if either isoform can rescue the interstitial axon branching phenotype (Fig. 3A). We found that only LRRTM4-S was able to rescue the ectopic layer 2/3 CPN interstitial axon branching observed in *Lrrtm4* null mice (Fig. 3B, C). The restriction of interstitial axon branching by LRRTM4 in layer 4 is, therefore, isoform-specific. We prepared several truncated variants of LRRTM4-S to define cytoplasmic domain requirements for interstitial CPN axon branching inhibition (Fig. S3A). Deletion of the entire IC domain, as well as removal of, or mutations in, the PDZ-binding motif failed to rescue the axon branching phenotype in *Lrrtm4^-/-^* layer 2/3 CPNs (Fig. 3D, E, F). We also investigated the subcellular localization of these truncated LRRTM4 variants *in vivo*, and we found that all of the IC mutant LRRTM4-S variants were present throughout all layer 2/3 CPN neuronal compartments (Fig. S3D). Taken together, these results show that the IC domain of LRRTM4 is required to constrain layer 2/3 CPN interstitial axon branching.

**Fig. 3.**
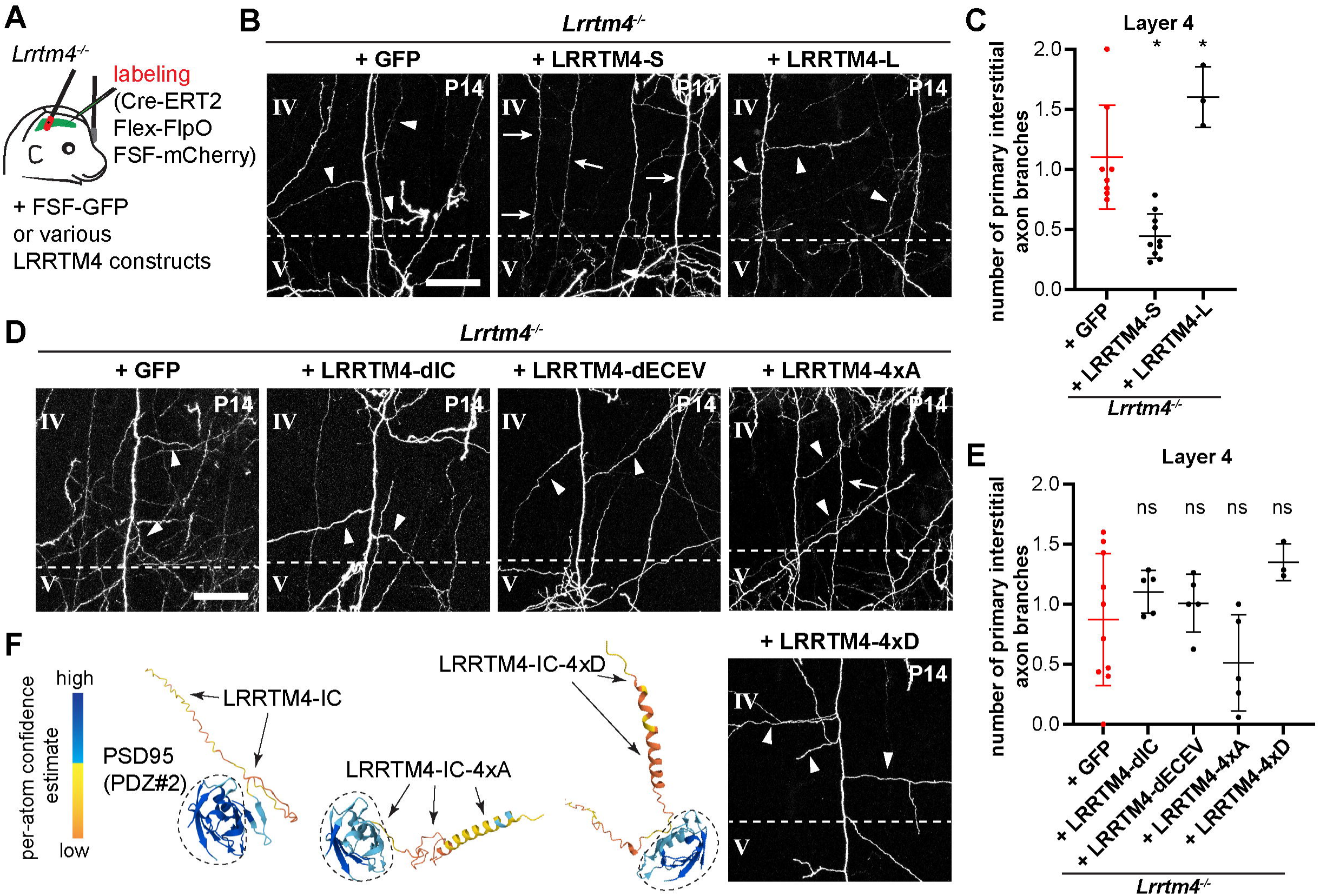
Structure-function analysis of LRRTM4. (A) Schematic of the experiment. (B) A short, but not long LRRTM4 isoform (LRRTM4-S and LRRTM4-L, respectively) rescues ectopic interstitial axon branching in *Lrrtm4^-/-^* mice. In the control condition, plasmid with GFP was electroporated. Scale bar: 50 µm. (C) Data quantification from the experiment shown in the panel (B). control (+GFP) n=8, LRRTM4-S n=10, LRRTM4-L n=3, * p<0.05. (D) Intracellular (IC) domain of LRRTM4 is necessary to restrict interstitial axon branching. LRRTM4 constructs where either entire IC domain (LRRTM4-dIC) or the terminal -ECEV motif (LRRTM4-dECEV) were replaced with GFP (see Fig. S3A), or where the -ECEV motif was mutated (4xA, 4xD), do not rescue ectopic interstitial axon branching in *Lrrtm4^-/-^* mice. In the control condition, plasmid with GFP was electroporated. Scale bar: 50 µm. (E) Data quantification from the experiment shown in the panel (D). Control (+GFP) n=10, LRRTM4-dIC n=5, LRRTM4-dECEV n=5, LRRTM4-4xA n=5, LRRTM4-4xD n=3. (F) AlphaFold 3 model of LRRTM4 IC domain interaction with a PSD95 PDZ domain. Note that according the prediction only in a 4xD mutant the interaction between the terminal aminoacids and PDZ domain is fully disrupted, which is in line with a trend seen in a phenotypic data.

We previously showed that inhibiting a GSK3β-MAP1B-tubulin tyrosination signaling pathway in layer 2/3 CPNs suppresses interstitial axon branching in layer 4 (17). Therefore, we hypothesized that LRRTM4 lies upstream of this signaling pathway. This idea is supported by genetic interactions between *Lrrtm4* and *Gsk3*β (on a *Gsk3*α*^+/-^* background) showing that loss of GSK3β suppresses ectopic interstitial axon branch formation *in vivo* resulting from loss of LRRTM4 (Fig. 4A, C). Alternatively, inhibition of GSK3β activity using a dominant-negative GSK3β expression construct significantly decreased interstitial axon branching in *Lrrtm4*-deficient layer 2/3 CPNs (Fig. 4B, D). GSK3β regulation of MAP1B leads to modulation of tubulin tyrosination, which in turn regulates interstitial CPN axon branching (17,29). We find here that inhibiting tubulin tyrosination using CRISPR-mediated knockout of Tubulin tyrosine ligase (TTL) also suppresses interstitial axon branching in *Lrrtm4*-deficient layer 2/3 CPNs (Fig. 4B, E). Together, our results support a novel role for LRRTM4 in mediating an interstitial axon branch-constraining signal imparted by extracellular cues in layer 4 to the CPN axon cytosol (Fig. 4F).

**Fig. 4.**
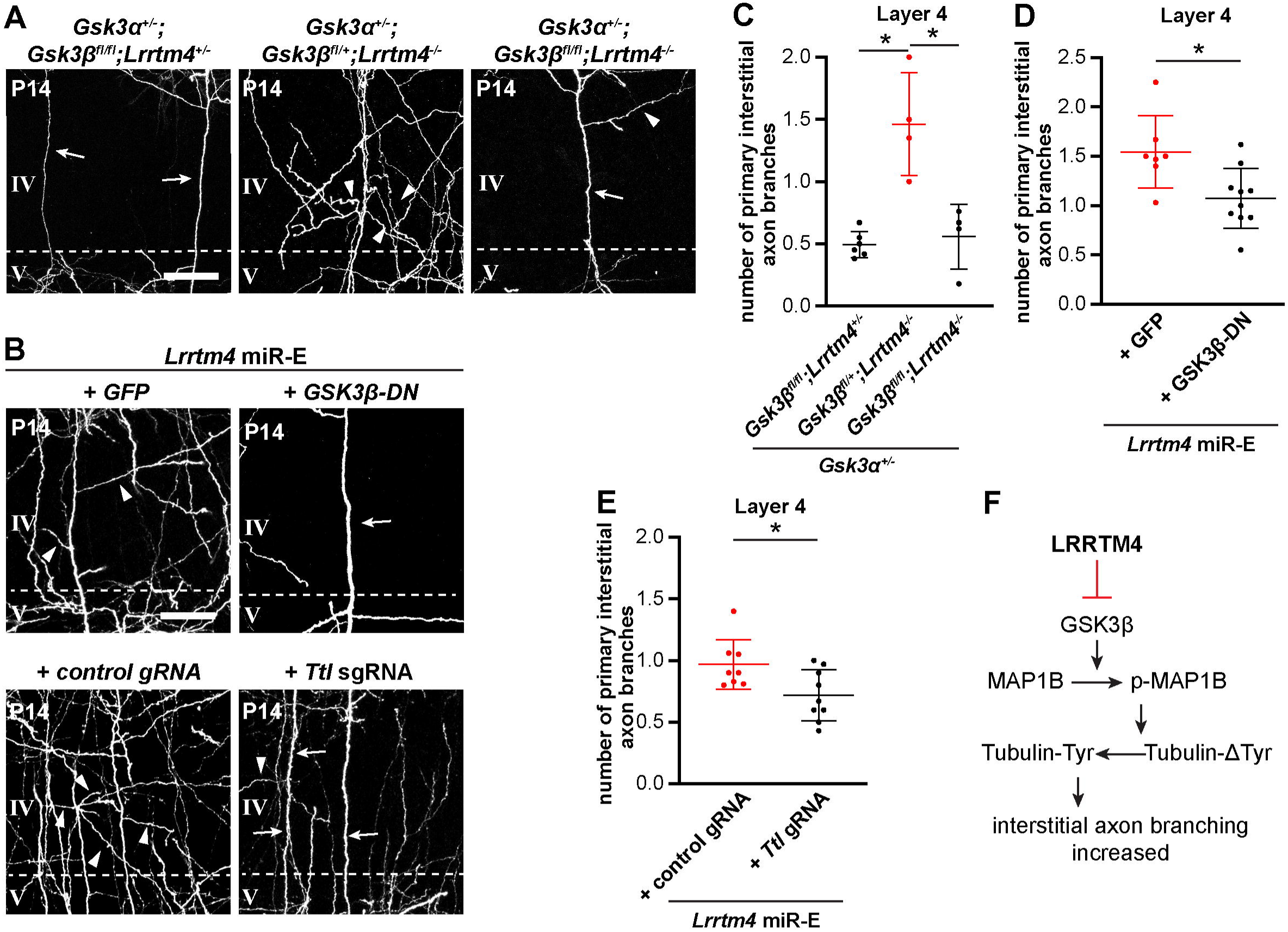
LRRTM4 mediates interstitial axon branching through GSK3β-MAP1B-tubulin tyrosination pathway. (A) Analysis of interstitial axon branching in *Gsk3*α*;Gsk3*β*;Lrrtm4* mutants. Loss of *Gsk3*β (left panel) does not affect interstitial axon branching in the layer 4 (arrows). Loss of *Lrrtm4* increases rate of branching (middle panel, arrowhead). Loss of *Gsk3*β prevents formation of ectopic interstitial axon branches in the layer 4 in *Lrrtm4^-/-^* (arrows). Scale bar: 50 µm. (B) Epistasis analysis of LRRTM4 and GSK3β-MAP1B-tubulin tyrosination pathway components. Knockdown of *Lrrtm4* in layer 2/3 CPNs increases interstitial axon branching in the layer 4 (arrowheads, upper panels). Simultaneous electroporation of dominant-negative GSK3β (GSK3β-DN, control conditions with GFP) or CRISPRs for *Ttl* removal (*Ttl* sgRNA, control conditions with scrambled sgRNA) normalizes rate of branching. Scale bar: 50 µm. (C) Data quantification from the experiment shown in the panel (A). *Gsk3*α*^+/-^;Gsk3*β*^fl/fl^;Lrrtm4^+/-^* n=6, *Gsk3*α*^+/-^;Gsk3*β*^fl/+^;Lrrtm4^-/-^* n=4, *Gsk3*α*^+/-^;Gsk3*β*^fl/fl^;Lrrtm4^-/-^* n=4, * p<0.05. (D) Data quantification from the experiment shown in the top panels in (B). GFP n=7, GSK3β-DN n=10, * p<0.05. (E) Data quantification from the experiment shown in the bottom panels in (B). control n=8, *Ttl* gRNA n=9 * p<0.05. (F) Summary of the proposed signaling pathway. LRRTM4 restricts interstitial axon branching in the layer 4 through inhibition of GSK3β-MAP1B-tubulin tyrosination axis.

### Unc5D and Glypicans expressed in layer 4 CPNs inhibit layer 2/3 CPN interstitial axon branching

Potential LRRTM4 binding partners have been previously identified via mass-spectrometry analyses and also by large-scale unbiased screens for interactors with LRR domain-containing proteins that are also cell adhesion molecules (20,30,31). We hypothesized that the relevant LRRTM4 ligand in the layer 2/3 CPNs would be enriched in complementary layer 4 CPNs. However, very few of these reported ligands show laminar-specific expression or enrichment in the neocortical layer 4 of the developing neocortex (Table S2). Our transcriptomic profiling data identified genes encoding transmembrane, membrane-associated, and secreted proteins whose expression is enriched in layer 4 CPNs during early postnatal murine development (Table S2). We found that AlphaFold-driven prediction analyses of potential interactions between these proteins and the LRR domain of LRRTM4 identified putative LRRTM4 ligands (32). Therefore, we designed a screen (Fig. S4A, and see Materials and Methods) for testing non-cell autonomous roles of membrane-associated or extracellular molecules expressed in layer 4 CPNs on layer 2/3 CPN interstitial axon branching. We prepared plasmids expressing either gRNAs or miR-Es that abrogate the expression of these layer 4-expressed genes and introduced them into layer 4 of CD1 WT mouse embryos using IUE at E13.75. Then, at E15.5 a second IUE was performed in the very same embryos to robustly label layer 2/3 CPNs (Fig. S4B, C). These experiments reveal that depletion of the single-pass transmembrane protein Unc5D, or removal of two Glypicans (GPC5, GPC6), from layer 4 CPNs leads to significantly greater layer 2/3 CPN interstitial axon branching in layer 4 than is observed in wild type mice (Fig. 5A, B). In contrast, layer 2/3 CPNs in *Gpc4^-/-^* mice did not show ectopic interstitial axon branches formation, suggesting the effect is dependent on specific glypican interactions (Fig. S4B). Importantly, Unc5D is robustly and selectively expressed in layer 4 during the initial phase of interstitial axon branching during the first postnatal week (Fig. 5C, and Fig. 2 in ref (33)). In a cell surface binding assay (34,35), the LRRTM4 ectodomain fused to placental alkaline-phosphate (LRRTM4-AP) binds to GPC5 and GPC5/Unc5D expressed in Cos7 cells (Fig. S4D, E). Glypicans (GPCs) are glycosylphosphatidylinositol (GPI)-linked heparan sulfate proteoglycans (HSPGs), and previous data show that LRRTM4 in other contexts interacts with glypican heparan sulfate (HS) residues (19,20). Indeed, *in silico* modeling based upon a cryo-EM-generated model of Unc5D/GPC interactions suggests that glypicans could serve to bridge Unc5D and LRRTM4 in a heteromultimeric complex (36). Consistent with this protein structural model, we found that an LRRTM4 mutant protein deficient in HS-binding (LRRTM4-nonHSPG) (21), a result of three amino acid substitutions (R157A, K158A, K206A) previously shown to block LRRTM4/HS interactions, when expressed in layer 2/3 CPNs was not able to rescue ectopic layer 4 interstitial axon branching in *Lrrtm4^-/-^* mutants (Fig. 5D, E). Therefore, HSPG binding is required for LRRTM4 interstitial axon branching inhibition.

**Fig. 5.**
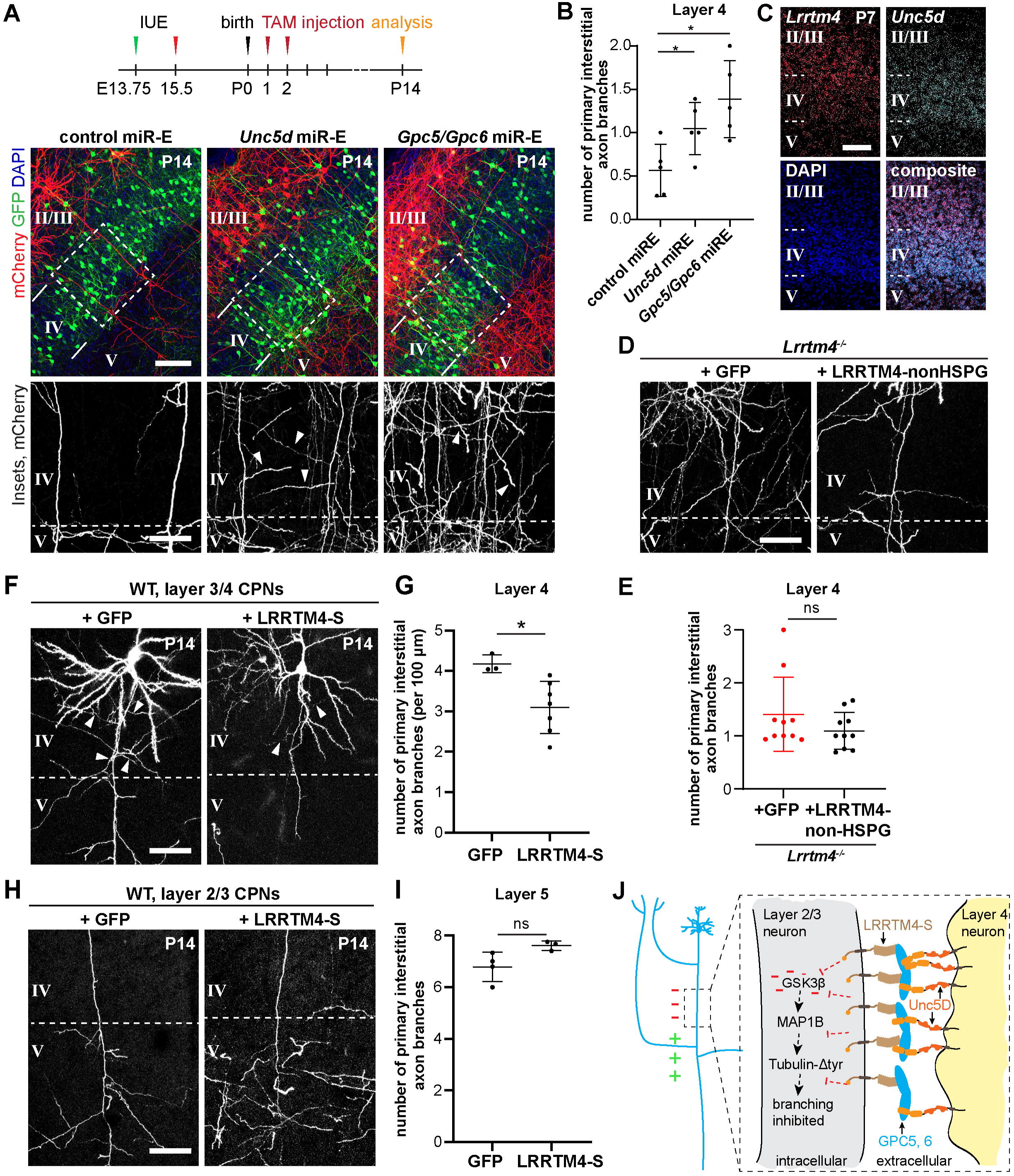
Layer 4-derived Unc5D and Glypicans inhibit interstitial axon branching of layer 2/3 CPNs. (A) Dual electroporation experiment for investigating layer4-derived factors for inhibiting interstitial axon branching. Schematic of the experiment is shown on the top: embryos were electroporated with GFP and mirR-E constructs at E13.75 to target layer 4 CPNs, and again at E15.5 to target layer 2/3 (*pCAG-Cre-ERT_2_*, *pEF1-Flex-FlpO*, and *pCAG-FSF-mCherry*, to drive sparse expression of mCherry). Knockdown of *Unc5d* (middle panel) or simultaneous knockdown of *Gpc5* and *Gpc6* (right panel) in layer 4 CPNs increases interstitial axon branching of layer 2/3 CPNs in cortical layer 4. Scale bar: 100 µm (composite images), 50 µm (insets). (B) Data quantification from the experiment shown in the panel (A). For each condition n=5, * p<0.05. (C) *In situ* hybridization chain reaction (HCR) reveals complementary expression of *Lrrtm4* (red) and *Unc5d* (cyan) transcripts in the layer 2/3 or layer 4, respectively, at P7 cortex. Scale bar: 100 µm. (D) Ability of LRRTM4 to bind HSPGs is necessary to inhibit interstitial axon branching. Overexpression of HSPG binding-deficient LRRTM4 mutant (LRRTM4-non-HSPG) does not rescue ectopic interstitial axon branching in *Lrrtm4^-/-^* layer 2/3 CPNs. Scale bar: 50 µm. (E) Data quantification from the experiment shown in the panel (D). Control (+GFP) n=10, LRRTM4-non-HSPG n=10 (F) LRRTM4 GOF in layer 4 CPNs decreases interstitial axon branching of these neurons in cortical layer 4. Arrowheads depict primary interstitial axon branches. Scale bar: 50 µm. (G) Data quantification from the experiment shown in the panel (E). control GFP n= 3, LRRTM4-S n= 7, * p<0.05. (H) LRRTM4 GOF in layer 2/3 CPNs does not have an effect on interstitial axon branching of these neurons in cortical layer 5. Scale bar: 50 µm. (I) Data quantification from the experiment shown in the panel (G). control GFP n= 4, LRRTM4-S n= 3. (J) A model for LRRTM4-mediated laminar-specific restriction of interstitial axon branching.

We sought to investigate whether this proposed LRRTM4/Unc5D/GPCs complex can be generalized to other CPN populations with respect to functions critical for inhibiting interstitial axon branching. Ectopic expression of LRRTM4 in layer 4 CPNs, neurons that do normally branch in layer 4 but do not express LRRTM4, inhibited layer 4 interstitial axon branching (Fig. 5F, G). In contrast, overexpression of LRRTM4 in layer 2/3 CPNs did not influence interstitial axon branching of these CPNs in the layer 5 (Fig. 5H, I). Taken together, these results suggest that a complex consisting of Unc5D, GPCs, and LRRTM4 inhibits laminar-specific axon branching of layer 2/3 CPNs in the layer 4. Our observations support Unc5D as one of the very first spatially-restricted cues that directs laminar-specific regulation of CPN interstitial axon branching (Figure 5J). This mechanism for inhibition of interstitial axon branching likely includes GPCs serving to bridge Unc5D and LRRTM4 interactions (36). We propose that LRRTM4 subsequently signals to inhibit intracellular activation of the axon branch-promoting GSK3β-MAP1B-tubulin tyrosination pathway within layer 2/3 CPNs to ultimately inhibit layer 4 interstitial axon branching in a laminar-specific manner.

## Discussion

The cerebral cortex is a laminated structure, and individual cortical layers are populated by neurons with similar functional properties (37). Accurate interlaminar and intralaminar connectivity is essential for cortical functions and on a cellular level depends upon stereotyped laminar-specific interstitial axon branching (4,38). A plethora of anatomical studies in several mammalian species define axonal architectures of cortical projection neurons (CPNs) across layers and regions (reviewed in (1,39)). However, despite a growing understanding of cortical neuron gene expression profiles and a growing interest in the cell surface proteome (40), the molecular logic underlying developmental programs that shapes CPN connectivity patterns remains largely incomplete. In particular, axonal membrane proteins capable of linking extracellular cues with intracellular molecular signaling components that regulate interstitial axon branching patterns have until now remained unknown. In this study, we took advantage of genetic perturbation and sparse neuronal labeling approaches to investigate this issue *in vivo* focusing on murine somatosensory layer 2/3 CPNs. We find that laminar-specific restriction of layer 2/3 CPNs interstitial axon branching in the layer 4 is mediated by novel cellular signaling events involving layer 4-specific membrane-associated cues, a transmembrane protein expressed on layer 2/3 CPNs, and a cytosolic signaling pathway, providing a link between extrinsic and intrinsic factors that mediate laminar specific CPN axon targeting.

In the somatosensory cortex, intracortical layer 2/3 CPNs axons project to the contralateral hemisphere; their projections within the ipsilateral cortex connect mainly to nearby layer 2/3 and layer 5 CPNs (11). Layer 4 excitatory neurons receive inputs from thalamic first-order nuclei and from the layer 6 corticothalamic neurons, but rarely from layer 2/3 and layer 5 CPNs (9). This connectivity pattern is first established by selective laminar-specific interstitial axon branching within these layers. Our results show that the leucin-rich repeat (LRR) protein LRRTM4, which is expressed by layer 2/3 somatosensory CPNs, prevents interstitial axon branching of layer 2/3 CPNs in layer 4. We also find that the transmembrane protein Unc5D, which is selectively expressed by layer 4 CPNs during early postnatal development (33,41), and also two GPI-linked glypicans that are expressed more broadly in multiple cortical layers (41), are necessary for this LRRTM4-mediated effect on interstitial axon branching of layer 2/3 CPNs in layer 4. The small family of LRRTM proteins that includes LRRTM4 has been previously characterized with respect to functions at excitatory synapses, where they act as cell adhesion molecules and facilitate neurotransmission (refs), making the alternate role for LRRTM4 elucidated here unexpected. LRRTM4 trans-synaptic interactors include Glypicans (GPC1-6), Neurexins, and PTPRσ (21). Interestingly, some of these molecules have also been shown to function during mammalian embryogenesis, regulating radial neuronal migration within developing cortex (42,43). For example, GPC3 is present on the membranes of apical progenitor cells and interacts with Unc5D expressed by radially migrating excitatory neurons during embryonic development, thus promoting their positioning to appropriate layers in the cortical wall (44). In addition, recent work (36) shows that LRRTM4 also regulates radial migration of these neurons through interactions with GPC4 on apical progenitors. Glypicans appear to elicit repulsive migratory responses by LRRTM4-positive neurons, however cytosolic mediators of this signal downstream LRRTM4 are not known. CryoEM structural data show that GPC3 and Unc5D form an octameric complex (44). Experimentally determined interaction sites on glypicans for LRRTM4 and for Unc5D are distinct (36,44). In line with these observations, *in silico* modeling (36) predicts the existence of an Unc5D-GPC3/4-LRRTM4 heteromultimeric protein complex. The antiparallel orientation of Unc5D and glypicans in this octameric complex is reminiscent of the Unc5D configuration in the Unc5D-FLRT2-Lphn3 heteromultimeric complex (43). The FLRT2 transmembrane protein also contains an LRR domain, and while *in trans* FLRT2-Lphn3 interactions are adhesive, the presence of Unc5D in this complex results in repulsion, for example between migrating excitatory neurons and apical progenitors in the developing neocortex (42). These observations support a model for a LRRTM4/GPC5-6/UNC5D heteromultimeric complex serving as a regulator of interstitial CPN axon branching; at synapses the interaction between presynaptic glypicans and postsynaptic LRRTM4 is adhesive, however in the context of interstitial axon branching Unc5D and glypicans together appear to elicit repulsive responses through LRRTM4 that inhibit CPN interstitial axon branching.

LRR domain-containing proteins constitute very large family, and these proteins serve many diverse functions, including in the immune and nervous systems (45). In Drosophila, LRR protein Capricious *in trans* interactions with Teneurin-m mediate dendritic segregation of olfactory projection neurons in the antennal lobe (46). In C. elegans, SAX7 binding to LRR protein DMA1 regulates stereotyped elaboration of PVD sensory neurons dendrites (47). DMA1 interacts with the cytosolic signaling protein TIAM1 to pattern quaternary PVD dendrites through localization of filamentous actin to the distal ends of dendritic branches (48). In contrast, during postnatal cortical development increased actin polymerization in CPNs induces only transient and short axonal membrane protrusions, and microtubule polymerization is necessary to stabilize these protrusions and develop interstitial axon branches (10,49). We have shown that GSK3β is necessary to promote interstitial CPN axon branching through tubulin tyrosination and increased microtubule dynamics (17). Inhibition of GSK3β, or decreasing tubulin tyrosination, prevents formation of interstitial axon branches, and our present data indicate that LRRTM4 is upstream of this pathway. It is possible that actin-mediated patterning of PVD dendritic branches and microtubule-mediated CPN interstitial axon branching represent two distinct mechanisms for establishing neuronal compartment-specific stereotyped architectures.

Defining the molecular mechanisms underlying stereotyped interstitial axon branching is key for understanding neuronal process guidance, the generation of overall neuronal morphologies, and the laminar organization of pre-and postsynaptic partners leading to functional connectivity. The novel interstitial axon branching signaling pathway we describe expands our understanding of how cortical connectivity develops, which thus far been investigated mainly with respect to cell fate acquisition and neuronal migration (50–52). Indeed most, if not all, mutations previously examined in mammalian systems that affect cortical neuron lamination result in neuronal migration defects; very few affect axon interstitial branches elaborated from the axon shaft (53), and only two of these have been assessed using robust quantitative sparse labeling (16,17). However, this understudied aspect of CPN morphology is critical for elaborating cortical circuits. How CPN axonal architecture and overall neuronal connectivity is altered in disorders presenting with cortical lamination defects, including Malformations of Cortical Development (MCDs), remains poorly understood. To date, there are very few *in vivo* analyses of interstitial axon branch regulation, and these have mainly focused on L2/3 somatosensory CPNs (16,17,54–57), or as recently presented, layer 5 corticospinal neurons (58,59). Our observations establish a foundation for investigating these questions. With recent advances in sparse genetic labeling and select perturbation of cortical neurons *in vivo* it is now possible to identify molecular regulators of both cortical and subcortical interstitial axon branching and begin to decipher the molecular logic underlying intraareal and interareal cortical connectivity across neuronal subtypes.

## Acknowledgments

We thank members of the Kolodkin and Mueller laboratories for their input on this work. We also thank Karina Chaudhari, Tzu-Hai Lin, Stephanie Sarbanes and Dan Pederick for critical comments on the manuscript, Jeremy Nathans and Tabrez Siddiqui for mouse reagents, and Hao Zhang for cell sorting for scRNA sequencing.

## Author contributions

Conceptualization: JZ, ALK

Methodology: JZ, SB, ALK

Investigation: JZ, BT, YX, XOJ, WMK, SS, ND, LGC, SB

Visualization: JZ, XOJ, SB, ALK

Funding acquisition: JZ, UM, ALK

Project administration: ALK

Supervision: UM, ALK

Writing – original draft: JZ, ALK

Writing – review & editing: JZ, SS, ALK

## Data, code, and materials availability

Source data are provided with this paper. A list of unique reagents used in the study is provided in Table S3. All materials that are part of this study are available upon request. All raw microscopy data and analyses related to this paper will be deposited at the Johns Hopkins Research Data Repository that is managed by Johns Hopkins Data Services (JHDS). This repository provides public access to these data through an established platform supported by storage and preservation practices that follow the Open Archival Information System reference model. Deposited data will be given a standard data citation and persistence identifier (DOI). Data are archived under a memorandum of understanding and renewed every 5 years with the PI’s consent. Raw data and sequencing files are deposited with the NCBI Gene Expression Omnibus (GEO) database with accession numbers GEO: GSE349528 (scRNA seq) and GSE342879 (bulk RNA seq).

## Supplementary Materials

## Materials and Methods

### Animals

Experiments were carried out in strict accordance with the recommendations in the Guide for the Care and Use of Laboratory Animals of the NIH. The animal protocol was approved by the Animal Care and Use Committees of the Johns Hopkins University School of Medicine (Protocol #:MO25M396). Timed pregnant CD1 wild-type females were obtained from Charles River Laboratory. The day of birth was designated as P0. Mice of both sexes were used in all experiments and were housed in a 12:12 light-dark (LD) cycle. Following mouse lines were used in this study: *Gsk3*α*^−/−^* and *Gsk3*β*^fl/fl^* (gifts from Feng-Quan Zhou) (1), *Lrrtm4^-/-^* (gift from Tabrez Siddiqui) (2), *Brn2^fl/+^* (3), *Nex-Cre* (Neurod6-Cre, a gift from Klaus-Armin Nave) (4). *Gpc4^-/-^* (gift from Jorge Filmus) (5).

### Reagents

All plasmids used in this study are listed in the Table S3 and are available upon request. Plasmids used for the bipartite labeling method are as described (6,7). Supernova plasmids are as described (8,9). Plasmids used for miR-E-mediated knockdown and CRISPR-Cas9-mediated knockout and knock-in experiments are as described (7,10). *Lrrtm4* cDNA was synthesized at IDT or Twist biosciences and cloned into pCAG-IRES-GFP vector, and in all gain-of-function experiments an -IRES-GFP cassette is present for the plasmid expression validation, as described (7). *Lrrtm4* truncated variants were generated by PCR mutagenesis. In all cases, multiple fragments were assembled together using a HiFi NEBuilder kit (NEB, E5520S). All new constructs were verified by restriction reaction and sequencing. For the purpose of *in utero* electroporations, endotoxin-free plasmid DNA was prepared using Nucleo Bond® Xtra Midi EF kit (Clontech, 740420.5).

### *In utero* electroporation surgeries

*In utero* electroporations were performed as described (7). Briefly, timed pregnant E15.5 mice were anesthetized with isoflurane and placed on a heating pad. The incision site was shaved, cleaned, and local anesthetic (Bupivacain) was applied subcutaneously. A small laparotomy was performed, and the embryos were removed and rinsed with warm sterile PBS. The lateral ventricles were then injected with small volumes (approximately 0.5–1 µl) of endotoxin-free DNA solutions in PBS with Fast Green dye. Embryos were electroplated with gene paddles (Harvard Apparatus) using a BTX square pulse electroporator (E15.5 parameters: 40 V, three 50-ms pulses with a 950-ms interval). Animals were placed on a heating pad to recover and pain was further controlled by subcutaneous injection of Buprenorphine. All procedures were conducted in accordance to our IUCAC-approved protocol.

### Double in-utero electroporation survey

Candidate proteins for surveying layer 4-derived interstitial axon branching inhibitory cues (Fig. S4A, Table S2) were chosen based on their known association with LRRTM4, or based on their selective expression in cortical layer 4. CRISPR pX458 plasmids (four sgRNAs per gene) or pCAG-GFP-miR-E constructs (three miR-E per gene) were prepared as described before (7). First *in utero* electroporations were performed at late E13.5 (∼E13.75) to target cortical layer 4, with a combination of pCAG-YPET (0.3 µg/µl, to mark the electroporated region), and either pX458 or pCAG-GFP-miR-E plasmids. Next, at E15.5, second surgery was performed in the same embryos to target layer 2/3 above the previously electroporated layer 4, as described above. Bulk mCherry was initially used, and upon qualitative assessment of mCherry signal in the layer 4 across all conditions a subset of genes was re-evaluated using sparse labeling (Table S2, Fig. S4C) as described.

### Sample processing and immunohistochemistry

Samples were processed as described (7). Animals were transcardially perfused with a modified PHEM buffer (27mM PIPES, 25mM HEPES, 5mM EGTA, 0.47mM MgCl2, pH=6.9) followed by ice-cold 4% PFA/PHEM with 5% sucrose and 0.1% Triton-X100. Brains were isolated and post-fixed overnight at 4 °C. Then, all samples were washed multiple times in PBS, sliced coronally (section width: P21 for WGA analysis 200 µm, P14 250 µm, P4-P8 200 µm) and incubated in a blocking buffer for at least 30 min at the room temperature (3% BSA with 0.3% Triton X100 and 0.02% Sodium Azide in PBS, filtered). Brain sections were incubated with primary antibodies (Living Colors DsRed Polyclonal antibody, 1:1000, Clontech 632496; chicken anti-GFP, 1:1000, AVES GFP-1010) dissolved in a blocking buffer with 5% normal goat serum (NGS) overnight at 4°C. Slices were then washed three times (each round at least 1h, room temperature) in PBST (PBS with 0.1% Triton-X100) and incubated in secondary antibodies and DAPI dissolved in PBST overnight at 4°C. Following final three washes in PBST (each round at least 1h, room temperature), sections were mounted on a glass slide using Fluorogel with DABCO (Electron microscopy sciences, 17985-01).

### Single-cell sequencing

Cortex of P13 embryos was dissected and dissociated into single cells using the Papain Dissociation System (#LK0031500, Worthington Biochemical) and GFP+ cells were sorted at the Bloomberg Flow Cytometry and Immunology Core (Johns Hopkins School of Public Health). Individual collected cells were processed for scRNAseq. Cell counts and viability were determined using the Cell Countess II with Trypan Blue. A maximum volume of 43.3 µl/sample was used for processing to target up to 10,000 cells. Cells were combined with RT reagents and loaded onto 10X Next GEM Chip G along with 3’ v3.1 gel beads. The NextGEM protocol was run on the 10X Chromium Controller to create GEMs, composed of a single cell, gel bead with unique barcode and UMI primer, and RT reagents. 100 µl of emulsion is retrieved from the chip and incubated (45 min at 53°C, 5 min at 85°C, cool to 4°C), generating barcoded cDNA from each cell. The GEMs were broken using Recovery Agent and cDNA cleaned, following manufacturer’s instructions using MyOne SILANE beads. cDNA was amplified for 11 cycles (3 min at 98°C, 11 cycle: 15 sec at 98°C, 20 sec at 63°C, 1 min at 72°C; 1 min at 72°C, cool to 4°C). Samples were cleaned using 0.6X SPRIselect beads. Quality control (QC) was completed using Qubit and Bioanalyzer to determine size and concentrations. 10 µl of amplified cDNA was carried into library prep. Fragmentation, end repair and A-tailing were completed (5 min at 32°C, 30 min at 65°C, cool to 4°C), and samples were cleaned up using double sided size selection (0.6X, 0.8X) with SPRIselect beads. Adaptor ligation (15 min at 20°C, cool to 4°C), 0.8X cleanup and amplification were performed by PCR using unique i7 index sequences. Libraries underwent a final cleanup using double sided size selection (0.6X, 0.8X) with SPRIselect beads. Library QC was performed using Qubit, Bioanalyzer and KAPA library quantification qPCR kit. Libraries were sequenced on the Illumina NovaSeq 6000 using v1.5 kits, targeting 50K reads/cell, at read lengths of 28 (R1), 8 (i7), 91 (R2). Demultiplexing and FASTQ generation was completed using Illumina’s BaseSpace software. Data were aligned to the mouse reference genome (refdata-gex-mm10-2020-A) publicly available at the 10X genomics’ website using the Cell Ranger pipeline.

### In situ hybridization chain reaction (HCR)

HCR probe hybridization and amplification were carried out according to manufacturer’s protocol (molecularinstruments.com) for fixed frozen cryosections. Hybridization was performed overnight at 4 °C with HCR probes designed and synthesized by Molecular Instruments against the following Mus musculus mRNA sequences: *Lrrtm4* (compatible with HCR hairpins B2), *Unc5d* (B5). Twenty pairs of probes, each at a concentration of 4 nM, were used per mRNA. This was followed by overnight amplification at room temperature with HCR hairpins coupled to Alexa Fluor 536 or 647, compatible with the appropriate initiators, at a concentration of 60 nM. Slides were then washed with 5X SSCTw (saline-sodium citrate buffer+0.1% Tween 20), counterstained with DAPI and mounted with Fluorogel/DABCO.

### Alkaline Phosphatase (AP) binding assay

AP assay was done as previously described (11,12). Cos7 cells were culturec in DMEM (Thermo Fisher, 11965092) supplemented with 10% FBS and 1% Penicillin/Streptomycin. LRRTM4-AP construct was transfected into Cos7 cells, and supernatant containing LRRTM4-AP protein was collected after 48 hours, filtered (0.40 µm), and concentrated using an Amicon 30 kDa column (Milliore, UFC9030). Then, Cos7 cells were transfected with GPC5, Unc5D, or both GPC5 and Unc5D (untransfected cells were used as a control). After 24 hours, cells were washed in HBHA buffer (HBSS with 0.5 mg/ml BSA, 20 mM HEPES pH 7.0, 0.5% NaN_3_) and incubated with LRRTM4-AP supernatant for 75 mins. Following six washes in HBHA buffer, cells were fixed with 60% acetone/3% PFA/20mM HEPES for 30 seconds, and rinsed with HBHA. Endogenous alkaline phosphatase was then inactivated by incubating the cells in HBS (150 NaCL, 20mM HEPES) at 65°C for 100 minutes. Finally, cells were washed in an AP buffer (100 mM Tris-Cl, pH 9.5; 100 mM NaCl; 5 mM MgCl_2_) and developed overnight in an AP buffer containing 0.33 mg/ml NBT and 0.17 mg/ml BCIP (Promega, S3771). Slides were then mounted with Fluorogel/DABCO.

### Quantification and statistics

Confocal image stacks were manually analyzed in ImageJ. First, we defined the borders between layers 2/3, 4 and 5 according to the DAPI signal. Primary interstitial axon branches elaborated from the main axon were quantified in the layer 4. The numbers of analyzed neurons/animals throughout all experiments are listed in the Table S4. WGA-mCherry^+^ neurons were scored in a randomly chosen 100×100 um region in the layer 4 in in the same-sized region directly beneath in the layer 5, to compute layer 4/5 ratio. 12 regions were quantified in each animal. Analyses were performed blindly with respect to genotype and experimental condition. Data were statistically analyzed by fitting a mixed effects model (Maxwell et al, 2018) as implemented in GraphPad Prism 11.0.2. This mixed model uses a compound symmetry covariance matrix and is fit using Restricted (Residual) Maximum Likelihood (REML). Significance was determined with either a t-test or a one way ANOVA with a post-hoc Tukey’s or Dunnett’s test. All p values are reported in Table S4.

## Supplementary Figure legends

**Table S1.** (separate file)

Single cell RNA sequencing processed data.

**Table S2.** (separate file)

LRRTM4 ligands determined experimentally and layer 4-specific genes used to create a list of candidate genes for double IUE survey.

**Table S3.** (separate file)

Plasmids and oligonucleotide sequences used in this study.

**Table S4.** (separate file)

Number of animals/neurons scored for each condition, including statistics.

---

**Fig. S1.**
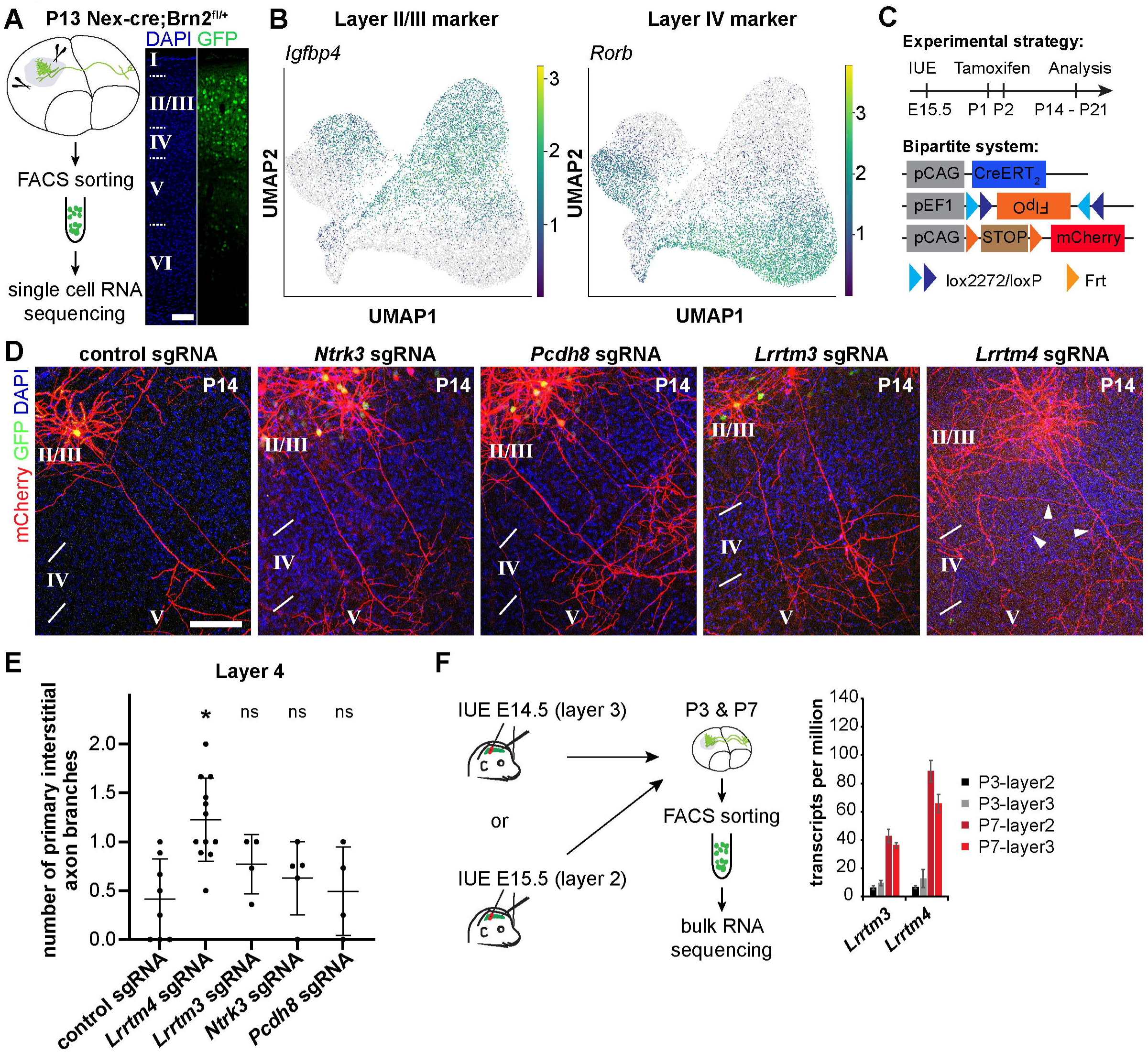
Identification of LRRTM4 as an interstitial axon branching regulator. (A) A schematic of upper layer CPNs isolation for scRNA seq analysis. Scale bar: 100 µm. (B) Unsupervised clustering of sequenced cells identifies layer 2/3 (enriched in *Igfbp4*) and layer 4 CPNs (enriched in *<u>Rorb</u>*). (D) CRISPR-mediated survey of genes encoding membrane proteins enriched in layer 2/3 CPNs. Scale bar: 100 µm. (E) Data quantification from the experiment shown in the panel (C). Each dot represents a single animal, approximately 10 - 15 neurons were scored per animal. Control n=7, *Lrrtm4* n=12, *Lrrtm3* n=4, *Ntrk3* n=5, *Pcdh8* n=3, * p<0.05. (F) Detection of *Lrrtm1-4* transcripts in the bulk seq of developing layer 2/3 CPNs. A strategy to isolate layer 2 and layer 3 neurons is shown on the left.

**Fig. S2.**
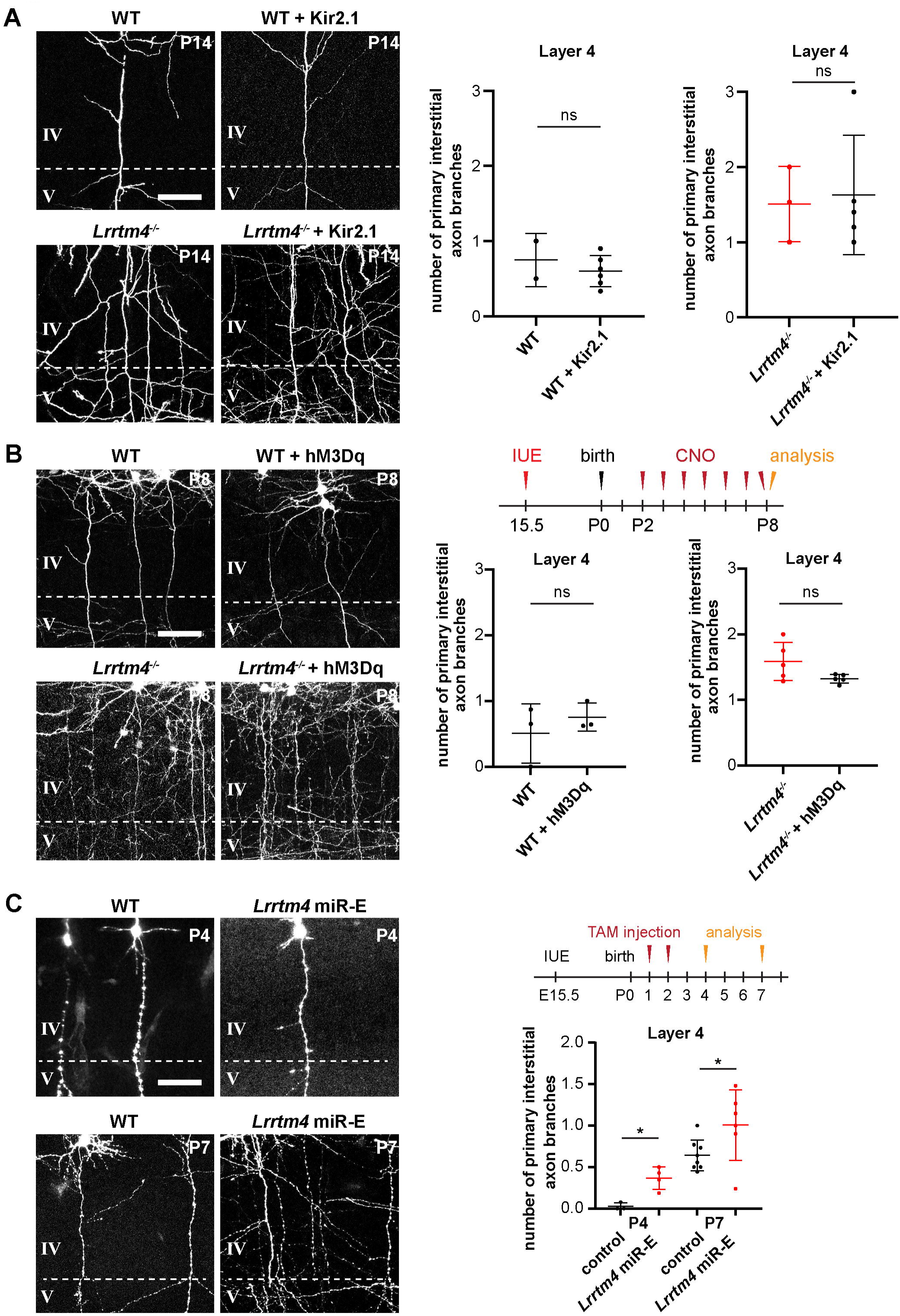
The role of neuronal activity on interstitial axon branching. (A) Overexpression of Kir2.1 channel in WT or *Lrrtm4^-/-^* layer 2/3 CPNs does not change extent of interstitial axon branching in layer 4. Scale bar: 100 µm. WT control n=2, WT Kir2.1 n=6, *Lrrtm4^-/-^* control n=3, *Lrrtm4^-/-^* Kir2.1 n=5. (B) Overexpression of hM3Dq in WT or *Lrrtm4^-/-^* layer 2/3 CPNs and subsequent application of clozapine-N-oxide (CNO) does not change extent of interstitial axon branching in cortical layer 4. Schematic of the experiment is shown in the upper right panel. Scale bar: 100 µm. WT control n=3, WT hM3Dq n=3, *Lrrtm4^-/-^* control n=5, *Lrrtm4^-/-^* hM3Dq n=5. (C) Knockdown of *Lrrtm4* from P1 causes defects in interstitial axon branching within the first postnatal week. Scale bar: 100 µm. P4 control n=3, P4 *Lrrtm4* n=4, P7 control n=6, P7 *Lrrtm4* n=5. * p<0.05.

**Fig. S3.**
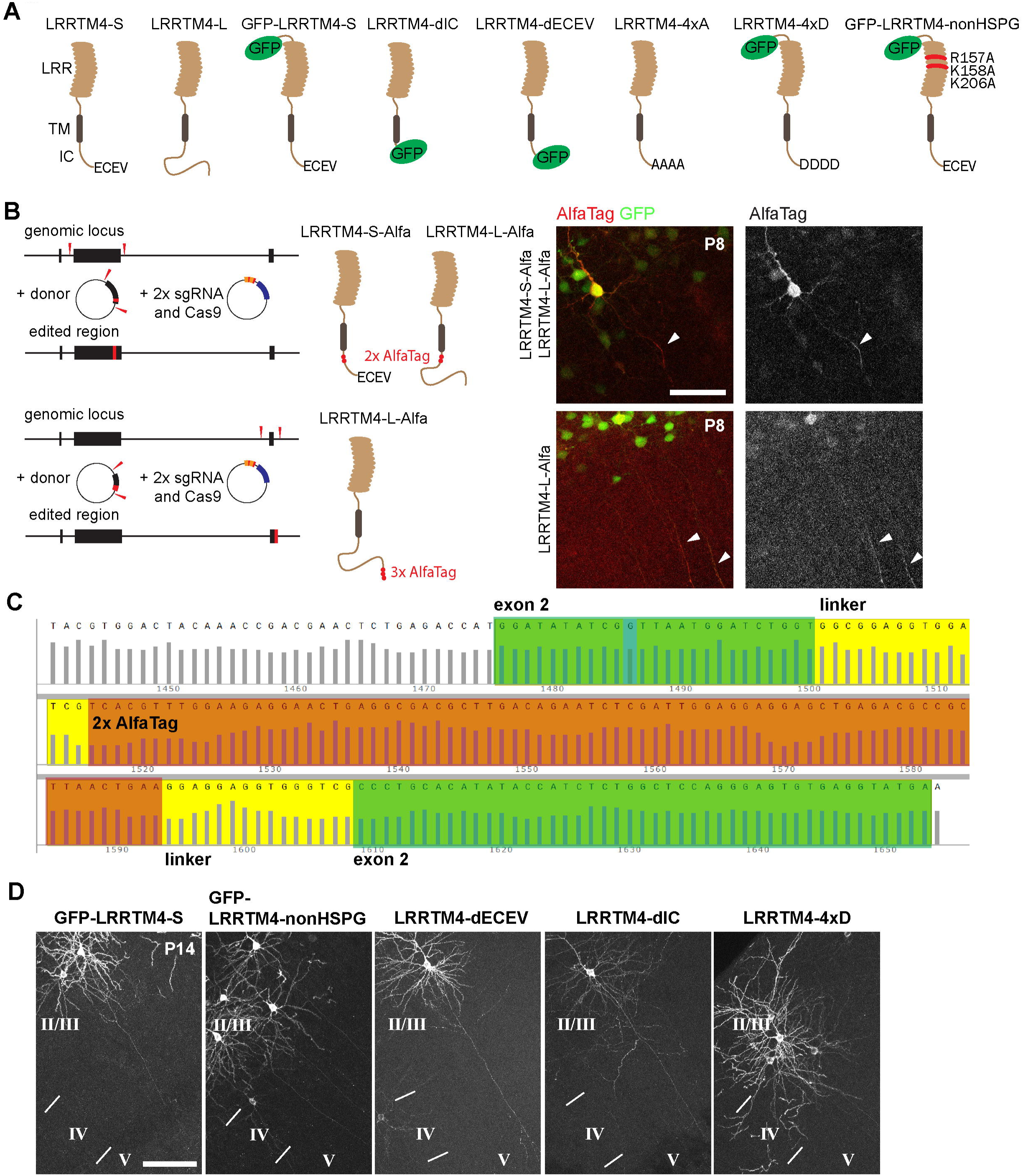
Subcellular localization of LRRTM4. (A) LRRTM4 constructs used in the structure-function experiments. LRR - leucin-rich-repeat domain; TM-transmembrane region; IC-intracellular domain. (B) Knock-in of the tandem AlfaTag into the *Lrrtm4* locus. Targeting exon 2 labels both LRRTM4 isoforms while targeting exon 3 selectively labels the long isoform. In both cases, AlfaTag was detected in somatodendritic compartments as well as in axons (arrowheads). Scale bar: 50 µm (C) Verification of a knock-in in RNA extracted from electroporated cortices. (D) Subcellular distribution of LRRTM4 variants fused with GFP. Scale bar: 100 µm.

**Fig. S4.**
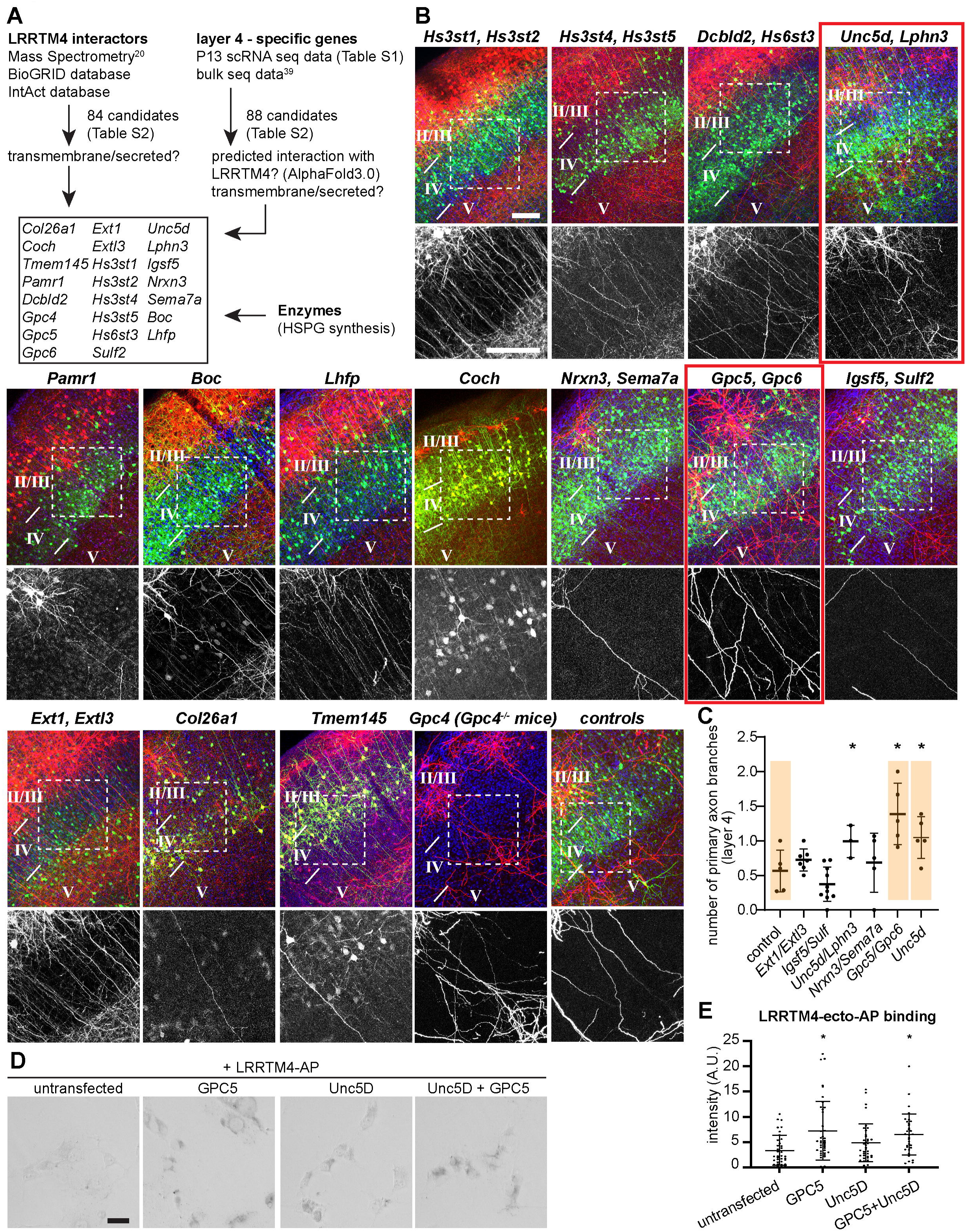
Identification of layer 4-derived proteins that inhibit interstitial axon branching of layer 2/3 CPNs. (A) A strategy to select candidate genes for the survey. (B) E13.75 embryos were first in utero electroporated with GFP and loss-of-function plasmids (see Table S3) to silence expression of indicated genes in the layer 4. Next, the same embryos were electroporated for the second time with bulk mCherry plasmids to label layer 2/3 CPNs. All samples were then inspected for the density of mCherry signal in the layer 4 and selected candidates were re-screened using sparse mCherry labeling of layer 2/3 CPNs. Scale bars: 100 µm. (C) Quantitative analysis of L2/3 CPN interstitial axon branching in the layer 4 with disrupted expression of selected candidate genes. Positive hits are shown in red rectangles. * p<0.05 (data points highlighted in yellow columns are shown in the Figure 5). (D) Cos7 cells were transfected with plasmids encoding GPC5, Unc5D, or both GPC5 and Unc5D. After 24 hours, cells were incubated with LRRTM4–AP and then processed for alkaline phosphatase activity. Scale bar: 50 µm. (E) Quantification of alkaline phosphatase activity (n=33 - 40 cells per group). Cells transfected with GPC5, or both GPC5 and Unc5D, show significant binding of LRRTM4-AP. * p<0.05, Kruskal-Wallis ANOVA with Dunn’s posthoc test.

